# Non-viability of YY genotypes in *Cannabis sativa*: the X chromosome is essential for female gametophyte function

**DOI:** 10.64898/2026.12.22.776177

**Authors:** Ainhoa Riera-Begue, Connor Murray, Susanne Schilling, Rainer Melzer

## Abstract

Dioecy, the development of distinct male and female individuals, occurs in 6 % of the angiosperms. In *Cannabis sativa*, sexual identity is primarily governed by an X/Y sex chromosome system, one of the oldest known sex determination systems in plants. It therefore offers an ideal opportunity to study the developmental genetic and evolutionary changes associated with ancient sex determination systems as well as the extent to which the X chromosome is essential for gametophytic and sporophytic development.

Here, we leveraged the phenotypical plasticity of sex expression in *C. sativa* by inducing functional female flowers on genotypically male (XY) plants to perform an XY × XY cross and evaluate the occurrence and viability of YY “supermales”. The XX:XY ratio of the offspring was statistically indistinguishable from a standard XX × XY control cross, revealing a complete absence of YY individuals. These findings strongly indicate that functional female flowers on XY plants fail to produce viable Y-bearing female gametophytes. To investigate the underlying molecular mechanisms, we identified *C. sativa* orthologs of *Arabidopsis thaliana* genes located on the non-recombining region (NRR) of the X chromosome lacking a functional Y-chromosome counterpart. These candidates were then functionally annotated using Mercator4 and Gene Ontology (GO) terms transferred by homology from *A. thaliana*, allowing us to pinpoint genes with putative roles in female gametophyte development and fertilization. We propose that even though the ancestral sex determination system in *C. sativa* likely was restricted to the sporophyte, over evolutionary timescales this extended into a gametophytic sex determination system.

## Background

Most angiosperms are hermaphrodites, however 10 % of species develop unisexual flowers, either in the same individual, monoecy, or on separate individuals, dioecy (Renner, 2014). Dioecy is rare, since only 6 % of all flowering plants present this trait, however, it is widely spread across phylogenetic taxa, indicating that it emerged repeatedly during several independent evolutionary events (Renner, 2014).

Most dioecious angiosperms have a genetic sex determination system, although environmental factors may also influence sex expression (Iqbal et al., 2026). Several sex chromosome systems have evolved in plants, including female heterogametic systems (ZW/ZZ) and male heterogametic systems (XY/XX), as well as systems involving multiple sex chromosomes, such as X_1_X_2_Y and XY_1_Y_2_ (Jamilena et al., 2008; Charlesworth, 2016). Among these, the XY is the most commonly reported system in plants with characterized sex chromosomes.

According to the classical two-gene model, the evolution of heteromorphic sex chromosomes may have originated from mutations affecting male and female fertility at two different loci on a pair of homologous autosomes (Charlesworth, 2013). Recombination between these loci could generate sterile progeny, consequently, selection favoured the suppression of recombination around these loci, leading to the establishment of a sex-determining region (SDR) and formation of proto-sex chromosomes (Ming and Moore, 2007; Jay et al., 2024). Over time, the non-recombining region (NRR) may expand beyond the original SDR, shrinking the still recombining pseudo-autosomal region (PAR). As recombination remains suppressed, the two chromosomes evolve largely independently, accumulating sequence divergence which results in the accumulation of deleterious mutations, gene loss and a gradual degeneration on the Y chromosome (Ponnikas et al., 2018). Hence, regions where recombination was supressed for longer periods, i.e. older sex chromosomes, generally show greater X-Y differences than younger sex systems.

A consequence of this progressive Y chromosome degeneration is a decrease in viability of YY “supermale” individuals. In *Asparagus officinalis*, YY individuals can be produced by selfing andromonoecious flowers, which requires a Y-bearing ovule to develop and to be fertilized (Harkess et al., 2015). This indicates that, at this early stage of sex chromosome divergence, the Y has not yet degenerated enough to impair female gametophyte development (Harkess et al., 2017). Conversely, in *Silene latifolia*, whose Y chromosome is considerably more degenerated, Y-bearing ovules fail to develop in XY mother plants, eliminating the possibility of YY offspring this shows that the X chromosome becomes essential for female gametophyte development once Y degeneration has progressed sufficiently (Veltsos and Delph, 2019). An intermediate case is observed in *Mercurialis annua*, where YY individuals are viable but exhibit severely reduced male fertility due to defects in pollen development (Li et al., 2019). Consequently, investigating YY viability serves as a powerful tool to assess the functional degradation of the Y chromosome and the role of the sex chromosomes in plant development beyond sex determination.

When assessing the viability of plants carrying a Y chromosome it is also important to take into account the development of the gametophyte. In most angiosperms, including *C. sativa*, the female gametophyte follows the polygonum-type embryo sac (monosporic) development, which consists of two phases (Reiser and Fischer, 1993; Yankova-Tsvetkova et al., 2025). During megasporogenesis, one subepidermal cell at the top of the ovule primordia elongates and expands to form the archesporial cell and further specializes into the megaspore mother cell (2n) (MMC). This MMC undergoes meiosis producing a tetrad of four haploid cells, only one of which survives and develops into a functional megaspore. During megagametogenesis, this functional megaspore undergoes three rounds of continuous mitosis without cytokinesis producing the mature female gametophyte, known as the megagametophyte or embryo sac.

The eight nuclei subsequently cellularize to form a seven-celled female gametophyte consisting of one egg cell, two synergids, one central cell containing two polar nuclei and three antipodal cells. Once the embryo sac is fully developed, it needs to recognize an incoming pollen tube to promote the double fertilization to produce the seed. Since a YY zygote can only arise if a Y-bearing female gametophyte completes this process, X-linked genes acting at any of these steps could be essential for YY viability.

*Cannabis sativa* is one of the few dioecious crop species, and its sex is determined by a pair of heteromorphic sex chromosomes, with males being heterogametic (XY) and females homogametic (XX) (Moliterni et al., 2004; Riera-Begue et al., 2025). Its sex chromosomes are among the oldest described, estimated to have evolved approximately 21-28 million years ago in a common ancestor shared with hops (*Humulus lupulus)* (Prentout et al., 2021). Throughout this period, the expansion of recombination suppression has extended the NRR to cover around 70 % of the sex chromosome pair, leaving a PAR restricted to the first 30 Mb of the X chromosome (Toscani et al., 2026a; Prentout et al., 2021).

RNA-seq segregation analyses have identified over 500 sex-linked genes in *C. sativa*, revealing a heavily degenerated Y chromosome alongside a large non-recombining X region. Interestingly, despite this pronounced sequence and expression divergence, the X and Y chromosomes remain broadly homomorphic in overall size and morphology in contrast to other ancient plant sex systems such as *S. latifolia* (Prentout et al., 2020). Despite this well-documented Y degeneration, whether a YY individual can develop into a viable *C. sativa* plant remains unexplored. Although some reviews have listed *C. sativa* as having a viable YY genotype (Ming et al., 2011), the studies cited in support of this claim do not provide experimental evidence for viable diploid YY plants (Peil et al., 2003).

Here, we investigate the viability of YY *C. sativa* individuals (“supermales”). To test this, we leveraged the sexual plasticity of this crop by applying ethephon to induce functional female flowers on genetically male (XY) plants. Our genetic and genomic analyses indicate that, while sex determination in *C. sativa* was ancestrally restricted to the sporophyte, it has extended into a gametophytic sex determination system over evolutionary timescales.

## Results

To investigate the occurrence and viability of YY supermales in *C. sativa*, we established an experimental cross using the dioecious hemp cultivar ‘FINOLA’ (Figure 1A). Genotypically male (XY) plants were treated with ethephon to induce female flowers and subsequently pollinated with pollen from untreated (XY) males, resulting effectively in an XY × XY cross. Under standard mendelian inheritance, this cross is expected to yield a 1:2:1 genotypic ratio of XX:XY:YY. To establish a baseline for comparison, seeds from the same commercial ‘FINOLA’ seed lot used to source the parental plants for the XY × XY cross were grown alongside the ethephon-derived progeny under identical conditions. This control population had a sex ratio of 63 % female : 37 % male plants and thus was female-biased, indicating a reduced transmission of Y bearing pollen.

**Figure 1.**
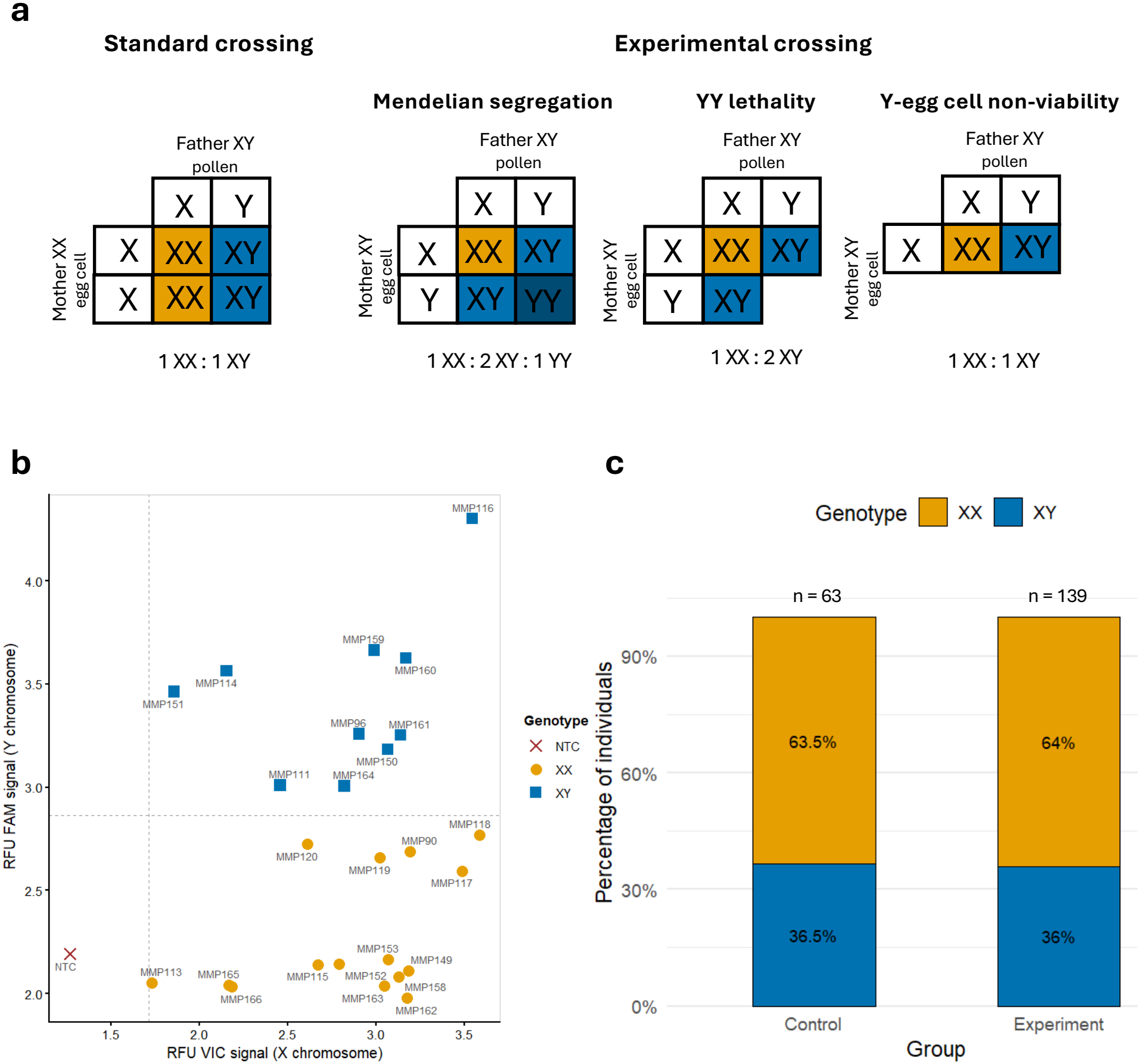
Sex genotypic of control samples and ethephon-derived cross. a) Stacked bar plot representing the percentage of XX (orange) and XY (blue) individuals in the control are experimental groups. b) Allelic discrimination plot of 25 samples sex-genotyped using the *CsPDS5-CASP* TaqMan assay. The X-axis shows relative fluorescence units (RFU) for VIC signal (X chromosome) and the Y-axis for FAM signal (Y chromosome). Orange and blue indicate XX and XY samples, respectively. c) Punnett squares predicting sex-chromosome genotypes of the control samples and the experimental cross.

The sex of the progeny resulting from the XY × XY cross was determined both phenotypically and genotypically. The phenotypic sex was determined based on the morphology of the flowers, in male plants the presence of pollen sacs and in female plants visible stigmas (Figure S1A). The genetic sex was determined using the *CsPDS5-CASP* assay (Riera-Begue et al., 2025)(Figure 1B). Phenotypic and genotypic sex determination showed 100 % agreement across all analysed individuals: all XX plants developed exclusively female flowers, while all XY plants developed male flowers. Analysis of flowering time revealed a consistent pattern between groups, XX females initiated flowering later than XY males in both the control and experimental population. Overall, control plants flowered slightly but significantly earlier than the experimental progeny, though the developmental difference between sexes remained proportional (Figure S1B and Table S1).

Genetic analysis of the populations revealed 40 XX (63 %), 23 XY (37 %) and 0 YY individuals in the control group (n=63), whereas the segregation in progeny of the XY × XY cross (n=139) was 89 XX (64 %), 50 XY (36 %) and 0 YY individuals (Figure 1C). The complete absence of YY individuals indicates that the X chromosome is indispensable for *C. sativa* development. In the ethephon-derived (XY × XY) cross the standard mendelian 1:2:1 ratio for XX:XY:YY was therefore strongly rejected (Table 1).

**Table 1.** Goodness-of-fit χ^2^ tests for observed and expected genotypic ratios in control and ethephon-derived progeny.

| **Hypothesis tested** | **Genotypes observed (XX:XY:YY)** | **Expected ratio (XX:XY:YY)** | **χ<sup>2</sup>** | **df** | **p-value** |
|---|---|---|---|---|---|
| **Control (XX × XY)** |  |  |  |  |  |
| H: mendelian segregation | 40:23:0 | 1:1:0 | 4.59 | 1 | 0.0322 |
| **Ethephon-derived cross (XY × XY)** |  |  |  |  |  |
| H1: mendelian segregation | 89:50:0 | 1:2:1 | 124.91 | 2 | 2.2x10<sup>-16</sup> |
| H2: YY lethality | 89:50:0 | 1:2:0 | 58.94 | 1 | 1.63x10<sup>-14</sup> |
| H3: Y-female gameotphyte non-viability | 89:50:0 | 1:1:0 | 10.94 | 1 | 9.4x10<sup>-4</sup> |

The absence of YY individuals could reflect either post-zygotic or pre-zygotic non-viability. Under post-zygotic non-viability, Y bearing female gametophytes would form normally and could be fertilized by either X- or Y-bearing pollen, but either the resulting YY zygotes fail to develop or a very early stage of seedling development in YY plants is interrupted. In this scenario, as the female gametophyte can bear either an X or a Y chromosome, a segregation ratio of 1:XX:2:XY:0YY would be expected for the progeny of an XY × XY cross (Figure 1A). In contrast, if a Y-bearing female gametophyte is non-viable or remains unfertilized, only female gametophytes with an X chromosome will progress in the life cycle, yielding an expected 1XX:1XY ratio (Figure 1A).

To distinguish between those two scenarios, we compared the observed genotype frequencies with those expected under two models: post-zygotic YY lethality (1XX:2XY:0YY) and pre-zygotic Y-bearing female gametophyte non-viability (1XX:1XY:0YY) (Figure 1C and Table 1).

The observed frequencies deviated significantly from a 1:2 XX:XY ratio expected under a post-zygotic lethality model (χ2 = 58.94, *p* = 1.63×10^-14^; Table 1). Our conclusion remains fundamentally the same if we take into account that the control population has a distorted sex ratio of 63 % female : 37 % male individuals (supplementary note 1). Further evidence that post-zygotic lethality does not explain the observed segregation ratios come from the analysis of seed germination data. Out of the 300 seeds sown per group, 153 germinated in the ethephon-derived group (51 %) compared to 178 in the control group (59.3 %). This difference was a statistically significant reduction (χ^2^ = 3.88, df = 1, p = 0.049), but lower than 25 % mortality expected under a complete YY post-sowing zygotic lethality model, indicating that YY seeds do not exist.

We next tested the ethephon-derived progeny against a 1XX:1XY segregation ratio that would be expected for pre-zygotic mortality with a non-viable Y bearing female gametophyte. The ethephon derived population significantly deviated from a 1:1 segregation ratio (Table 1), with a bias towards XX plants (64 % XX plants). However, this bias was similar to the control population (XX × XY, 63 % XX plants). This indicates that the ethephon-derived cross behaves identically to a standard XX × XY cross (χ^2^ = 0.005, p=value = 0.9414) (Figure 1A) in which no female Y bearing gametophytes are formed, strongly suggesting that Y-bearing female gametophytes are non-viable or non-functional in the XY × XY cross.

### Candidate X-linked genes for female gametophyte development and fertilization

*C. sativa* follows the polygonum-type embryo sac development (Yankova-Tsvetkova et al., 2025), which consists of two phases, megasporogenesis, the development of functional megaspores, and megagametogenesis in which the mature gametophyte is produced.

If a gene essential for any of the above-mentioned processes is located on the X chromosome but absent on the Y chromosome it would explain the non-viability of Y chromosome bearing female gametophytes. Consequently, candidate gene identification in *C. sativa* was carried out via orthology mapping to *Arabidopsis thaliana*. *A. thaliana* and *C. sativa* are both eudicots that undergo Polygonum-type embryo sac development (Drews and Koltunow, 2011; Yankova-Tsvetkova et al., 2025), hence potentially conserving the core molecular pathways governing gametophyte development.

Through a targeted literature review, we compiled a set of 20 candidate genes specifically involved in egg cell development or fertilization in *A. thaliana* whose disruption results in female sterility (Table 2). Putative *C. sativa* orthologs were identified by tBLASTn of the *A. thaliana* protein sequences against the *C. sativa* reference genome, followed by reciprocal BLAST against the *A. thaliana* proteome and, for multigene families, comparison with published phylogenies. Of the 20 candidate genes, four presented putative orthologs on the *C. sativa* X chromosome: *WINDHOSE* (*WIH*), *AGL80*, *CYTOKININ INDEPENDENT 1* (*CKI1*) and *EGG CELL-SPECIFIC 1* (*EC1.1*) (Table 2). However, the first three genes are located in the PAR (0-30 Mb) of the X chromosome (Figure 2A) (Prentout et al., 2021). In contrast, EC1.1 was located in the NRR (at ca. 40 Mb), yet it still retained a Y counterpart (Figure 2A) with 100 % identity at mRNA and also genomic level between X and Y chromosome, suggesting the Y chromosomal copy may remain functional (Figure 2B).

**Figure 2.**
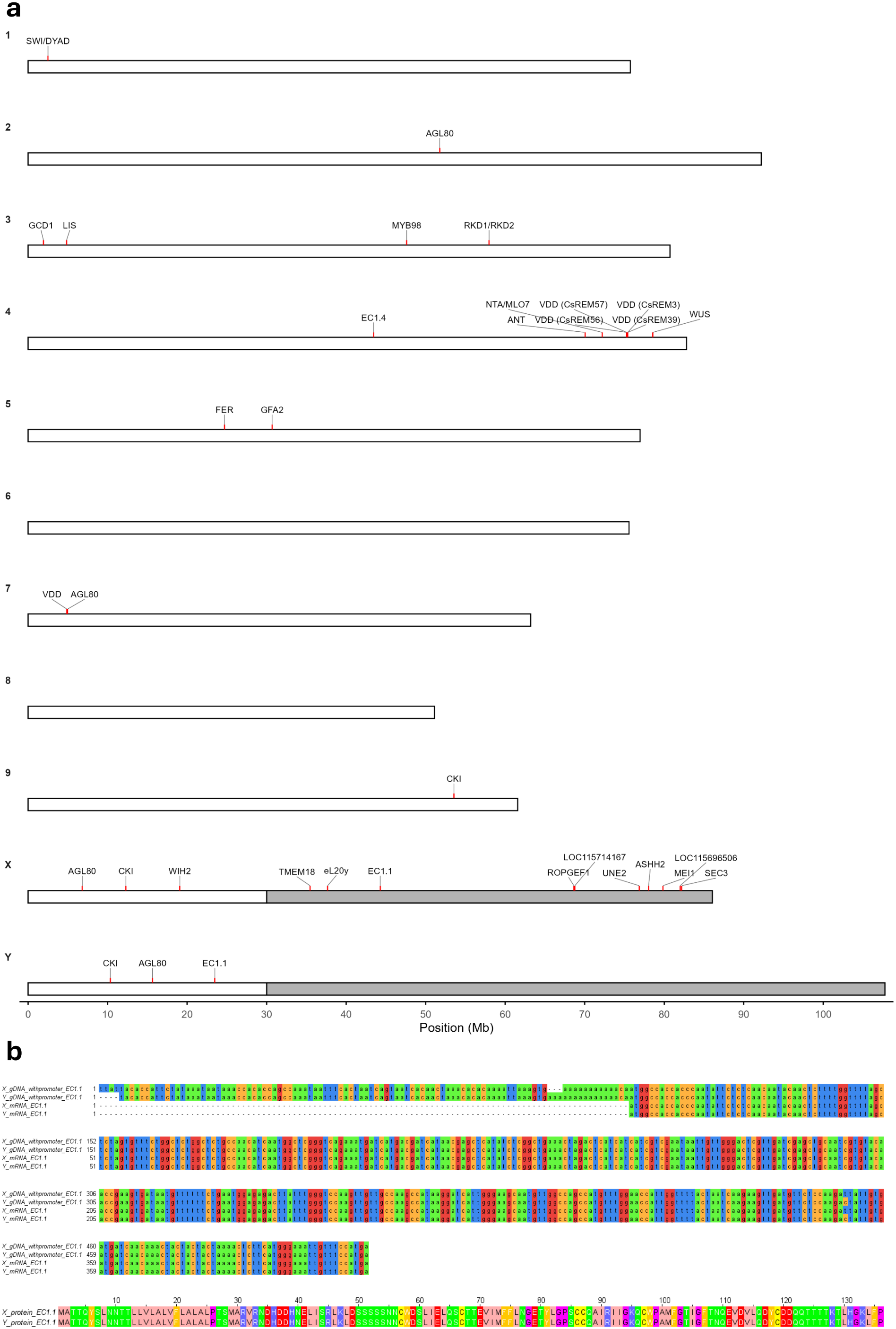
Candidate genes on the *C. sativa* sex chromosomes and sequence comparison of EC1.1 between X and Y. a) Genomic location of candidate genes across the *C. sativa* chromosomes. Chromosomes 1-9, X and Y are drawn to scale (Mb). The pseudoautosomal region (PAR, 0-30Mb) of the X and Y chromosomes is shown in white and the non-recombining region (NRR) in grey. Gene names correspond to the functional name of the *A. thaliana* ortholog, for genes with multiple copies on the same chromosome the *C. sativa* annotation ID is given in parentheses. b) Alignment of the X and Y version of *EC1.1,* showing genomic DNA (gDNA) with 100 bp of upstream sequence, mRNA and protein. Nucleotides are coloured by base and amino acids using the Zappo colour scheme (amino acids coloured by physicochemical properties). Sequences were aligned with MAFFT v7.526 and visualized in Jalview v2.11.5.2.

**Table 2.** Candidate genes involved in female gametophyte development and fertilization in *A. thaliana*, and their putative orthologs in the *C. sativa* reference genome.

| **Gene name** | **Function** | **Mutants in *A. thaliana*** | **LOC ID**<br>***A. thaliana*** | **LOC ID**<br>***C. sativa*** | **Chromosome**<br>***C. sativa*** | **Notes** |
|---|---|---|---|---|---|---|
| *SPOROCYTELESS (SPL)* | Key regulator of transition from somatic to reproductive cell identity. | Fail to develop both pollen mother cells and megaspore mother cells. | AT4G27330 | NA | NA | No gene annotated as *SPL* in *C. sativa* and no hits found in blast |
| *WUSCHEL (WUS)* | Promotes MMC formation within the ovule primordium. Acts downstream SPL. | Defective for MMC specification, abnormal ovule development. | AT2G17950 | LOC115711960 | 4 | Retrieved by tBLASTn |
| *WINDHOSE 1 and 2 (WIH1 and 2)* | Promote shift from somatic cells to reproductive germ cells. | Double mutants present a defect in the formation of MMC | *WIH1*<br>AT5G67600 | LOC115703110 | X | Gene annotated as *WIH2* |
|  |  |  | *WIH2*<br>AT2G41420 |  |  |  |
| *SWITCH1 (SWI1/DYAD)* | Required for chromosome cohesion and proper progression female meiosis | Abnormal female meiosis thus defective megaspore formation and female sterility | AT5G51330 | LOC133030175 | 1 | Retrieved by BLASTn |
| *AINTEGUMENTA (ANT)* | Plays a major part in the morphogenesis of ovules and in the initiation and growth of vegetative and floral organ primordia | Integuments don’t develop and megasporogenesis is blocked at tetrad stage | AT4G37750 | LOC115712812 | 4 | *AP2/AIL* multigenic family, 3 additional hits in *C. sativa* also annotated as *AP2-like*, none in the X chromosome |
| *Gametophytic factor 2 (GFA2)* | Required for normal female gametophyte development and mitochondrial function | Mutants fail before producing a functional embryo sac. | AT5G48030 | LOC115716668 | 5 | Annotated as *GFA2* |
| *CYTOKININ INDEPENDENT 1 (CKI1)* | Histidine kinase required for specification of central cell identity within the embryo sac | Defective female gametophyte development and abnormal embryo sac. | AT2G47430 | LOC115723124 | 9 | Annotated as *CKI1*, best e-value |
|  |  |  |  | LOC133032696 | X | Annotated as *CK1-like*, lower e-value but reciprocal BLAST top hit |
| *VERDANDI (VDD)* | Acts downstream of the STK/SHP1/SHP2 ovule-identity network to ensure correct differentiation of synergid and antipodal cells. | These cells have abnormal identity, fertilization becomes inefficient and plant becomes semisterile | AT5G18000 | LOC115713000 | 4 | These 5 REM genes were retrieved by tBLASTn, but none is a clear ortholog based on the REM phylogeny (Toscani et al., 2026b). |
|  |  |  |  | LOC115711998 |  |  |
|  |  |  |  | LOC115712608 |  |  |
|  |  |  |  | LOC115714716 |  |  |
|  |  |  |  | LOC115697054 | 7 |  |
| *AGL80* | Required for central cell differentiation | Defective embryo sac maturation and female sterility | AT5G48670 | LOC115721035 | 2 | Three genes annotated as *AGL80* |
|  |  |  |  | LOC115696265 | 7 |  |
|  |  |  |  | LOC115702176 | X |  |
| *LACHESIS (LIS)* | Prevents accessory cells from adopting gametic cell fate | Accessory cells differentiate gametic cell fate and disruption of normal embryo sac patterning | AT2G41500 | LOC115711124 | 3 | Annotated as *PRP4-like*, functional domain name, consistent with LIS known role |
| *MYB98* | Controls synergid cell differentiation and pollen tube guidance | The embryo sac forms but it is non-functional | AT4G18770 | LOC115710597 | 3 | Annotated as *MYB98-like*. Top hit by tBLASTn |
| *RWP-RK domain-containing (RKD) RKD1 and RKD2* | Transcription factors that help establishing the identity of the female gametophyte | Abnormal cellular organization and differentiation | *RKD1*<br>AT1G18790 | LOC115710509 | 3 | Retrieved by tBLASTn. *C. sativa* likely retains a single copy of the *RKD* family |
|  |  |  | *RKD2*<br>AT1G74480 |  |  |  |
| *GAMETE CELL DEFECTIVE 1 (GCD1)* | Mitochondrial protein essential for final maturation of the egg and central cell | The egg cell is small and immature, and the central-cell polar nuclei fail to fuse. Double fertilization can occur but embryo initiation and endosperm development fail. | AT5G62270 | LOC115709922 | 3 | Annotated as *GCD1* |
| *FERONIA (FER)* | Receptor kinase expressed in synergids. It is central receptor of pollen tube. | The mutant cannot properly receive the pollen tube leading to fertilization failure | AT3G51550 | LOC115717645 | 5 | There are 5 genes annotated as receptor-like protein kinase *FER*, none in the X. This one is the top hit . |
| *LORELEI (LRE)* | Co-receptor and chaperon of FER. | The mutant cannot properly receive the pollen tube leading to fertilization failure | AT4G26466 | NA | NA | No ortholog candidate identified, the hits all resolve via reciprocal BLAST to paralogs *LLG1/LLG2*, not *LRE* |
| *NORTIA (NTA/MLO7)* | Transmembrane protein localised in the synergid endomembrane system acting downstream of FER-LRE signalling | Similar to *FER* and *LRE* but weaker | AT2G17430 | LOC115713722 | 4 | Annotated in *C. sativa* as *MLO9* |
| *EGG CELL-SPECIFIC 1 (EC1.1-EC1.5)* | Belongs to a family that produces peptides that promotes sperm-cell activation and fusion with the egg cell. | Reduces egg-cell fertilization and disrupts the normal preference for fertilization of the egg cell. | *EC1.1*<br>AT1G76750 | LOC115709077 | X | Annotated as *EC1.1* and top hit by tBLASTn |
|  |  |  | *EC1.2*<br>AT2G21740 | LOC115713516 | 4 | This gene is annotated as *EC1.4* in *C. sativa*, and tBLASTn of *EC1.2-5* retrieve this one as top hit. |
|  |  |  | *EC1.3*<br>AT2G21750 |  |  |  |
|  |  |  | *EC1.4*<br>AT4G39340 |  |  |  |
|  |  |  | *EC1.5*<br>AT5G64720 |  |  |  |

Because in our dataset no putative female gametophyte essential candidate genes were uniquely retained on the non-recombining region of the X chromosome, we next expanded our search to a chromosome scanning approach. We conducted a BLAST search comparing all protein sequences encoded across the X chromosome against the Y chromosome using tBLASTn. The resulting alignments were filtered to isolate genes located within the NRR and identify X genes lacking a functional counterpart on the Y.

Across the entire X chromosome, 4123 genes were identified, of which 1957 mapped to the PAR and 2166 to the NRR. Out of the 4123 genes, 2776 genes possessed a conserved counterpart on the Y chromosome, while 1357 were exclusive to the X chromosome. As expected, Y-chromosome retention was significantly higher in the PAR than in NRR: 82.1 % of PAR genes (1607) were conserved between the X and Y chromosome, compared to only 54 % of the NRR genes (1169), leaving a much higher proportion of X-exclusive genes in the NRR (997 genes, 46 %) compared to the PAR (350, 17.9 %).

To identify functional roles associated with these NRR X-exclusive loci, a Mercator functional annotation analysis was conducted on the 997 X-exclusive NRR genes. Of these, about two thirds (621) corresponded to protein-coding genes, while the remaining 376 loci corresponded to non-protein coding genes (lncRNA, pseudogene, snoRNA, snRNA and tRNA) lacking annotation in Mercator. Notably, among the 621 protein coding genes, nearly half (298, ∼48 %) fell into the “no assigned” or “uncharacterized” functional bins (Figure 3). The remaining annotated genes were distributed across various specific biological categories, with the most represented classes being RNA biosynthesis (51 genes), protein homeostasis via the ubiquitin-proteasome system (31 genes), solute transport (14 genes) and proteolysis (11 genes) (Figure 3).

**Figure 3.**
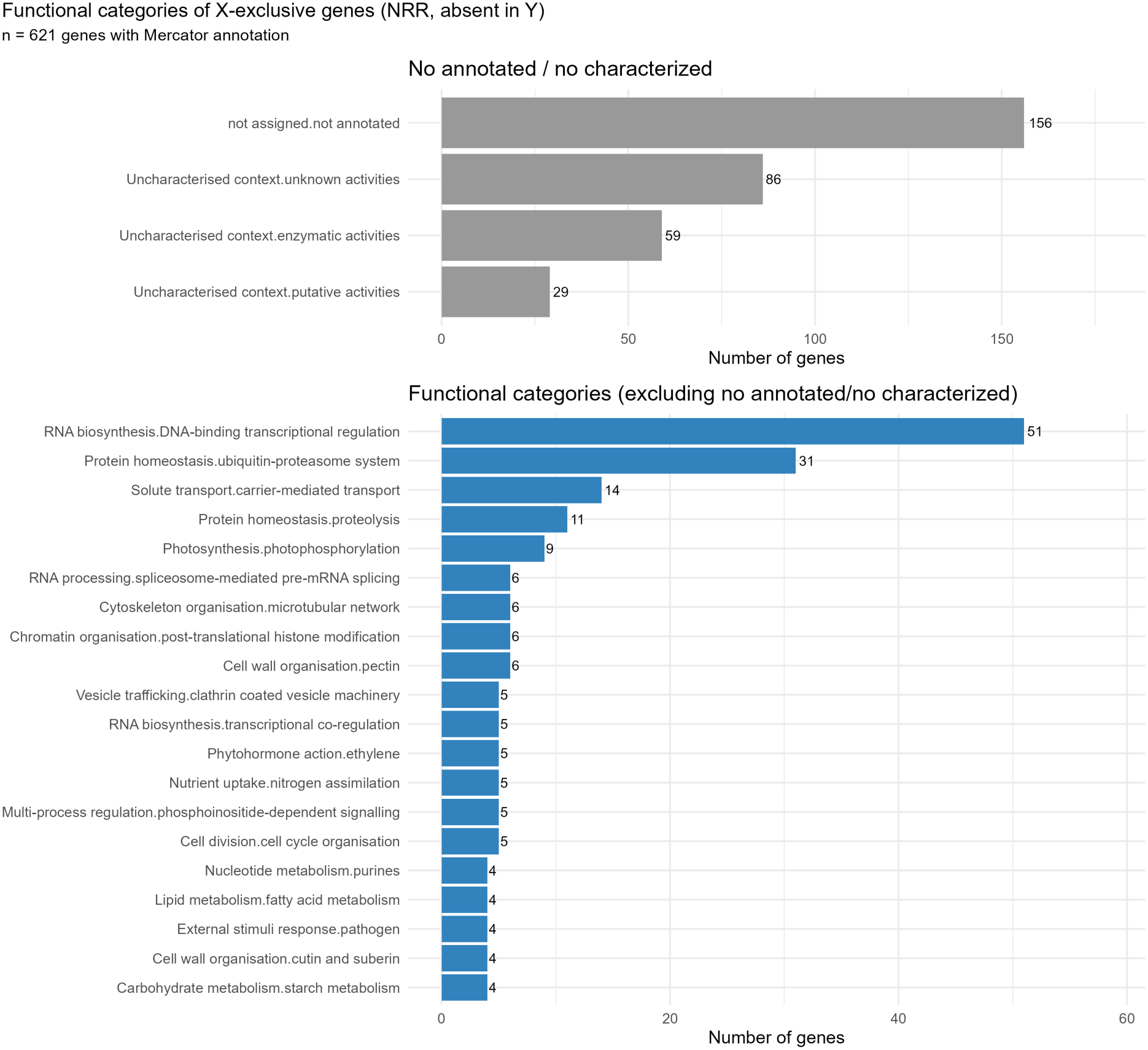
Mercator4 functional annotation of X-exclusive genes in the non-recombining region (NRR) of *C. sativa*. Upper panel shows the number genes classified into “not assigned, not annotated” or “uncharacterized”. Lower panel shows the number of X-exclusive NRR genes assigned to the 20 most represented functional bins with Mercator4, excluding categories shown in the upper panel. Bins are shown at the second level of the MapMan hierarchy and genes assigned to more than one bin are counted in each corresponding category.

Notably, the genomic analysis identified only one candidate gene based on keywords related to embryo sac development and/or fertilization on the Mercator4 functional annotation: LOC115696506. This gene encodes a putative leucine-rich repeat receptor-like serine/threonine-protein kinase (LRR-RLK) with similarity to *A. thaliana* At4g31250. The function of At4g31250 has not been described in the literature, but closely related *A. thaliana* genes function in the male gametophyte and are involved in pollen tube in pollen tube guidance during pollination and fertilization (Chang et al., 2013).

As the Mercator ontology has limited resolution for specific reproductive developmental processes, we complemented the functional annotation with a Gene Ontology Biological Process (GO BP) annotation inferred by homology with the *A. thaliana* proteome. This analysis was restricted to the 621 protein-coding X-exclusive NRR genes. BLASTp identified a best *A. thaliana* hit for 563 of them, of which 391 had at least one GO BP annotation (Figure 4A). Among these, only eight genes were annotated with GO terms related to embryo sac development or fertilization (Table 3; Figure 4B).

**Figure 4.**
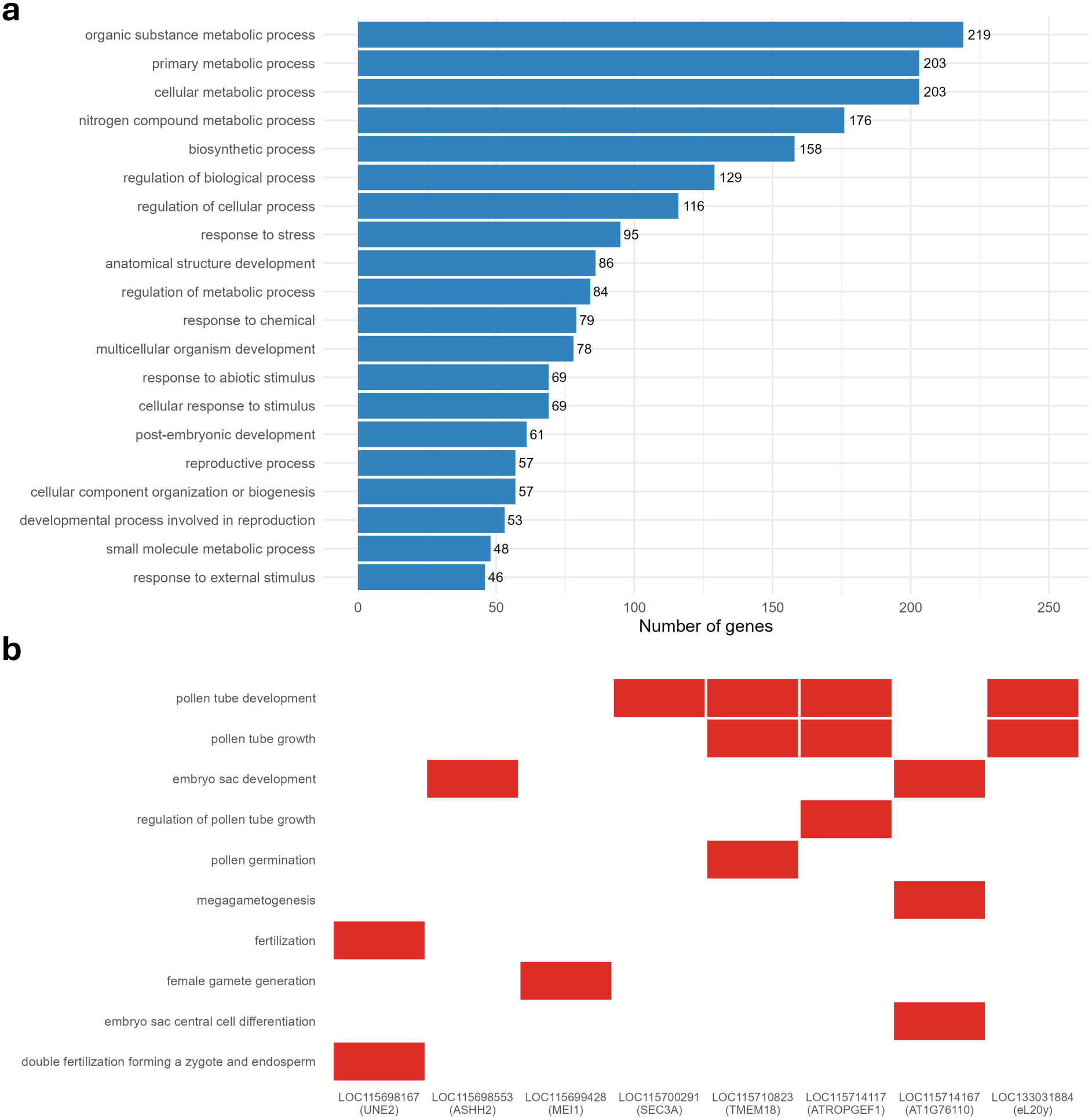
GO BP annotation by homology with *A. thaliana* of X-exclusive genes in the non-recombining region (NRR) of *C. sativa*. a) GO BP terms represented among the protein coding X-exclusive NRR genes. GO terms were transferred from the best *A. thaliana* BLASTp hit of each *C. sativa* protein. Bars show the number of genes annotated to each of the 20 most represented terms at level 3 of the GO hierarchy; genes can be annotated to more than one term. b) GO terms related to embryo sac formation and fertilization, and the *C. sativa* genes annotated to each of them. *C. sativa* gene identifiers (LOC) are shown together with the symbol or AGI code of their best *A. thaliana* hit. GO annotations in *C. sativa* are inferred by sequences homology and have not been experimentally validated.

**Table 3.** Genes on the NRR of the X chromosome with no Y chromosomal counterparts and annotated with Gene Ontology (GO) terms related to embryo sac development or fertilization.

| **LOC ID *C. sativa*** | **Best hit *A. thaliana*** | **GO BP** | **Function in *A. thaliana*** | **Amino acid identity (%)** |
|---|---|---|---|---|
| LOC115698167 | AT1G78130 (*UNE2*) | Fertilization and double fertilization forming a zygote and endosperm | Female gametophyte | 80.4 |
| LOC115698553 | AT1G77300 (*ASHH2*) | Embryo sac development | Sporophyte | 42.9 |
| LOC115699428 | AT1G77320 (*MEI1*) | Female gamete generation | Sporophyte | 50.3 |
| LOC115714167 | AT1G76110 | Embryo sac development; Embryo sac central cell differentiation and megagametogenesis | Male gametophyte | 66.8 |
| LOC115714117 | AT4G38430 (*AtROPGEF1*) | Pollen tube growth; Pollen tube development; Regulation of pollen tube growth | Male gametophyte | 63.1 |
| LOC115700291 | AT1G47550 (*SEC3A*) | Pollen tube development | Male gametophyte | 88.2 |
| LOC133031884 | AT2G34480 (*eL20y, AtL18aB*) | Pollen tube growth; Pollen tube development | Male gametophyte | 90.4 |
| LOC115710823 | AT1G34350 (*TMEM18*) | Pollen germination; Pollen tube growth; pollen tube development | Male gametophyte | 73 |

We next used publicly available data to analyse the expression of these eight genes in *A. thaliana* reproductive tissues (Klepikova et al., 2016) (Figure 5). The *ASHH2* and *AT1G76110* genes were preferentially expressed in anthers and showed very low expression in ovules and vegetative tissues, whereas the other six genes were expressed in ovules, anthers, flowers and vegetative tissues at similar levels (Figure 5A). We also examined the expression of the homologous genes in *C. sativa* throughout development, from cotyledon to flowering using published RNAseq datasets (Toscani et al., 2026b; Shi et al., 2025) (Figure 5B). The homolog of *AtROPGEF1* (LOC115714117) showed a clear tendency to be upregulated at reproductive stages regardless of plant sex. The *SEC3A* homolog (LOC115700291) was upregulated in females compared to males at all stages with no difference between vegetative and reproductive stages. The *eL20y* homolog (LOC133031884) was barely expressed throughout development. The remaining five genes were expressed in both vegetative and reproductive stages in both sexes.

**Figure 5.**
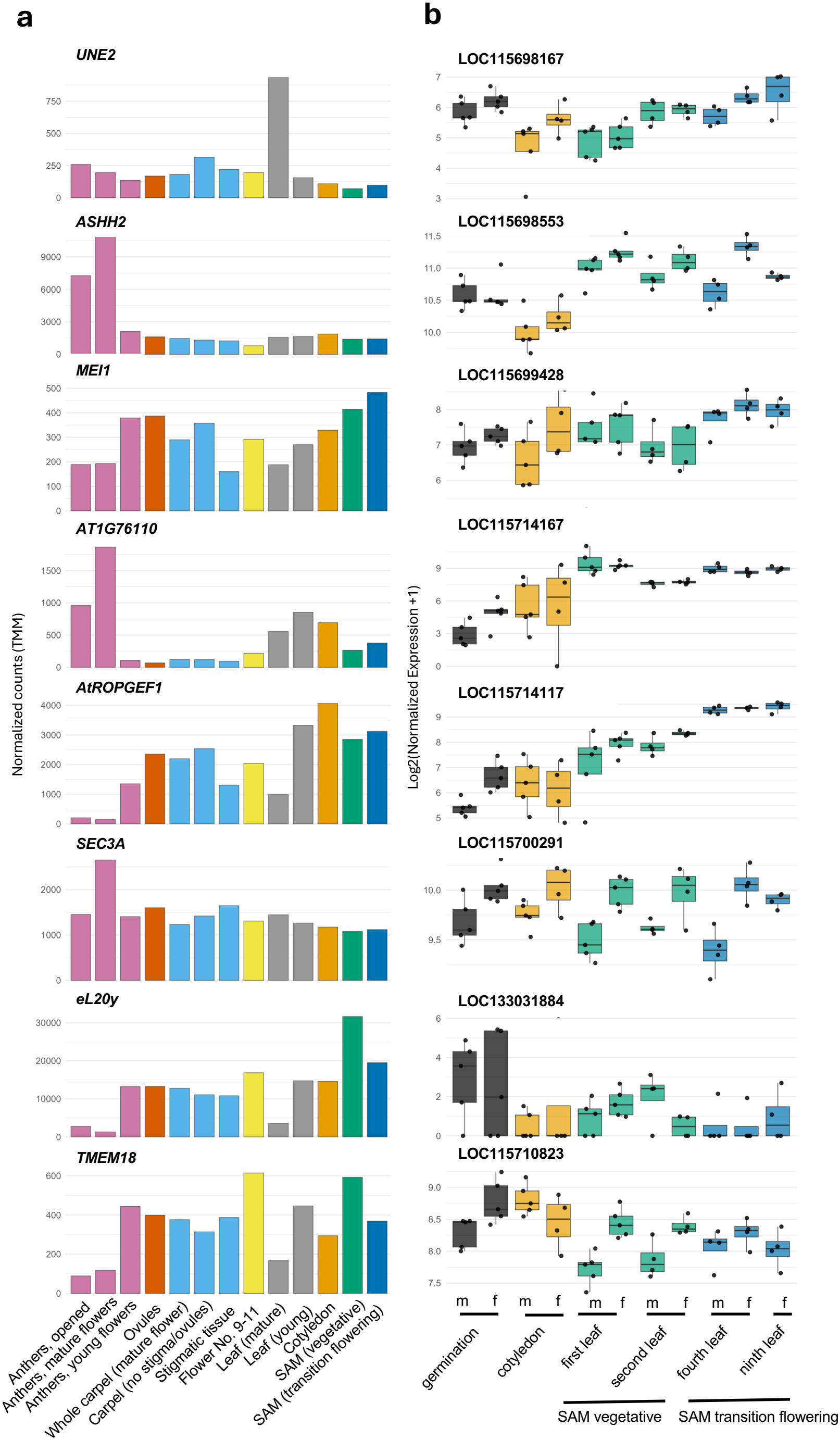
Expression of candidate genes in *A. thaliana* and *C. sativa*. a) Expression profiles of *UNE2*, *ASHH2*, *MEI1*, *At1G76110*, *AtROPGEF1*, *SEC3A*, *eL20y* and *TMEM18* across anther, ovule, carpel, flower, leaf and SAM samples in *A. thaliana*. Data were obtained from the TraVA transcriptome atlas (Klepikova et al.,2016) and are shown as normalized read counts. Flower No. indicates the position of the flower in the inflorescence at the anthesis of the first flower. b) Expression profiles of the *C. sativa* orthologs across six developmental stages of *C. sativa* including vegetative and reproductive stages. Colours are matched between panels for stages and tissues that are comparable between *C. sativa* and *A. thaliana*.

Overall, most of the candidate genes were broadly expressed across tissues and developmental stages in both species, except for *ASHH2* and *AT1G76110* which showed clear restriction to anthers in *A. thaliana*, and the homologs of *AtROPGEF1*and *SEC3A* in *C. sativa*, which were biased towards reproductive stages and females, respectively.

A literature survey of the function of the *A. thaliana* genes further revealed that only *UNE2* has been described as functioning specifically in female gametophyte development, whereas the rest of the genes either have a sporophytic or male gametophytic function (Table 3).

## Discussion

### Y bearing female gametophytes are not viable in *C. sativa*

To investigate the viability of YY “supermales”, we conducted a cross between ethephon-induce male (XY) plants acting as a female and a control XY male (XY × XY). Initial observations on phenotypic and genotypic sex of the progeny showed that males flowered earlier than females, and that phenotypic sex perfectly matched the genotypic sex. These findings indicate that the ethephon treatment in mother plants did not alter the relative developmental timing or phenotypic sex of the offspring (Figure S1 and 1C).

Overall, our data suggest that Y-bearing female gametophytes are not viable or functional and an X chromosome is essential for female gametophyte viability or fertilization (Table 1). A similar phenomenon has been reported in *S. latifolia*, where the absence of YY progeny and the reduced ovule production suggested that Y-bearing ovules failed to develop in the absence of an X chromosome (Veltsos and Delph, 2019).

### An UNE2 homolog is located on the X chromosome and might be essential for female gametophyte development in C. sativa

Several approaches were used to identify X chromosomal candidate genes important for female gametophyte development. Among the eight candidates obtained by GO BP, four showed annotations related to female gametophyte development and fertilization (Figure 4B; Table 3). LOC115698167 is homologous to *UNE2* (*UNFERTILIZED EMBRYO SAC 2*) in *A. thaliana*. *UNE2* encodes a Major Facilitator Superfamily (MFS) membrane transporter required for female gametophyte development and function. In *A. thaliana*, *une2* mutants display unfertilized ovules retained within the silique, with embryo sacs that develop normally and successfully attract the pollen tube but fail to undergo fertilization following tube arrival (Pagnussat et al., 2005). The expression profiles of *UNE2* and its *C. sativa* homolog are relatively similar, with broad expression across various developmental stages, indicating that the function of the gene may also be preserved between the two species. *UNE2* is also located relatively close to the end of the X chromosome, a region we previously speculated to have diverged first between X and Y chromosome (Toscani et al., 2026a). Together, those lines of evidence make *UNE2* a promising candidate to explain why female Y bearing gametophytes fail to develop in *C. sativa*.

The remaining candidate genes that were identified in our analysis all have close *A. thaliana* homologs that function either in sporophyte or male gametophyte development. LOC115698553 is homologous to *ASHH2* in *A. thaliana*. *ASHH2* encodes a histone lysine (K) methyltransferase (HMTase) involved in gametogenesis in *A. thaliana* required primarily at the sporophytic stage. The *ashh2* mutants show 80 % of mature ovules lacking an embryo sac, and a 90 % reduction in the number of functional pollen per anther (Grini et al., 2009). LOC115699428 is homologous to *MEI1* in *A. thaliana*, which encodes a protein involved in meiosis-specific DNA repair events and *mei1* mutants show reduced fertility due to defects in DNA processing during meiosis, affecting both male and female gametes (Mathilde et al., 2003). However, *MEI1* acts primarily at the sporophytic stage and mutants affect male as well as female gametophytes, so the *C. sativa* homolog is unlikely to account for the X chromosome requirement observed for female gametophyte development.

The *A. thaliana* homolog of LOC115714167 is annotated as HMG (high mobility group) box protein with an ARID/BRIGHT DNA-binding domain. ARID-HMG proteins are a plant-specific family that binds to AT-rich DNA regions (Hansen et al., 2008), and have been implicated in diverse functions, including pollen tube growth and pollen development (Sachdev et al., 2024; Xia et al., 2014). Since known ARIF-HMG proteins act mainly in male gametophyte development and this protein remains uncharacterized, LOC115714167 is a weak candidate for a female gametophytic function in *C. sativa*.

The remaining four *C. sativa* candidate genes all have *A. thaliana* homologs that function in the male gametophyte. *SEC3A* encodes an exocyst subunit required for embryo development and male gametophytic transmission in *A. thaliana* (Li et al., 2017; Zhang et al., 2013). *AtROPGEF1* is a member of a 14-gene family of ROP GTPase activators, several of which are expressed preferentially in pollen and control polarized tip growth (Zhang and McCormick, 2007; Chang et al., 2013). This family is partly functionally redundant, as quadruple mutants show only mild pollen tube defects (Bouatta et al., 2025). *eL20y* (also known as *L18aB*) encodes a ribosomal protein required for pollen tube competitiveness and early embryogenesis (Yan et al., 2016; Stępiński, 2025). Finally, *TMEM18* is essential for pollen tube growth and male fertility, and is mainly expressed in pollen grains and tubes, with additional expression in some vegetative tissues (Dou et al., 2016). Overall, these four loci are unlikely to be candidates to explain the requirement of the X chromosome for female gametophyte development, since their characterized roles are mainly associated with male gametophyte function.

In a Mercator functional annotation with the 997 X-exclusive NRR loci, nearly half of the loci mapped lacked functional characterization. This is consistent with the evolutionary dynamics of the NRR, as these regions accumulate fast evolving and specific genes, pseudogenes and transposable elements, which typically lack conserved functional annotation in model plant databases (Steinemann and Steinemann, 2000; Bachtrog, 2013; Gvozdev et al., 2005; Jamilena et al., 2008). The remaining genes were distributed across various biological categories, however based on a filtering for terms associated with female gametophyte development and fertilization only one gene emerged as a preliminary candidate, LOC115696506, assigned to a putative leucine-rich repeat receptor-like serine/threonine-protein kinase (LRR-RLK). This protein is closely related to the *A. thaliana* pollen receptor kinase (PRK) family, whose members are known to be involved in pollen germination and polarized growth (Chang et al., 2013). Given the reported role of PRKs in male gametophyte development, LOC115696506 appears to be an unlikely candidate to explain the requirement for an X chromosome during female gametophyte development.

### A female biased sex ratio in *C. sativa*

It is noteworthy that in both the control and ethephon treated population we observed a female-biased sex ratio, which aligns with previous reports of an intrinsic bias toward XX individuals in the *C. sativa* variety ‘FINOLA’ (Canadian Food Inspection Agency, 2023; Boersma et al., 2018). While the precise mechanisms in ‘FINOLA’ remain elusive, it is a possibility that putative pollen development genes located on the X chromosome make X pollen more viable or competitive and are therefore at least partly responsible for the female biased sex ratio. Similarly skewed ratios are documented in other dioecious species, such as *S. latifolia* and *Rumex spp*. In these plants, female bias is typically driven by male gametophytic disadvantages, including Y-bearing pollen competition, microspore abortion, segregation distortion or deleterious mutations accumulated on the NRR of the Y chromosome (Taylor, 1994; Stehlik and Barrett, 2005; Stehlik and Barrett, 2006; Stehlik et al., 2007).

### Conclusion

We have identified a number of candidates that may explain the non-viability of Y-bearing female gametophytes and the requirement of an X chromosome for proper embryo sac development and fertilization in *C. sativa*. Given the evidence discussed above, *UNE2* is the most plausible candidate to account for this phenomenon. Functional validation is needed to test these candidates directly. Additionally, relevant genes may exist among those not captured by the categories examined here, or among the genes lacking functional annotation, which cannot be ruled out as contributing to this process.

## Methods

### Seeds generation and plant cultivation

To generate a progeny from a XY × XY cross, *C. sativa* ‘FINOLA’ XY plants were subjected to ethephon treatment (1500 ppm supplemented with Tween20 0.1% v/v (Garcia-de Heer et al., 2025)) at third-leaf stage, before sex differentiation is visible, to induce female flowers that were pollinated with untreated ‘FINOLA’ XY plants.

Collected seeds were sown in a mix of compost, John Innes no2, vermiculite and perlite (2:1:1:1) and put them in dark for two days to promote germination, then red and blue LED lighting was applied under 18:6 photoperiod. Fifteen days after sowing, each individual seedling was repotted into individual pots with the same soil mix and photoperiod regime.

### Sex genotyping and phenotyping

The sex of the plants was assessed both genotypically and phenotypically.

Since ‘FINOLA’ is a dioecious cultivar, the phenotypic sex of the plants was determined by the presence of either the pollen sac of male flowers or pistillate flowers with visible stigmas of female flowers (Figure S1A).

For the genetic sex, the same day of the repotting one leaf from each plant was collected for DNA isolation using the DNeasy® Plant Mini Kit (Qiagen GmbH, Germany) according to manufacturer’s instructions, and sex was determined using *CsPDS5-CAPS* protocol (Riera-Begue et al., 2025).

### Identification of X-exclusive genes in the NRR

The longest protein isoform of each gene on the X chromosome in *C. sativa* was blasted against the Y chromosome sequence assembly of BooneCounty BCMb (Lynch et al., 2025), using tBLASTn (NCBI BLAST+ v2.16.0) on Galaxy. Gene coordinates were taken from the genome annotation, and genes were assigned to the pseudoautosomal region (PAR: 0-30 Mb) or the non-recombining region (NRR > 30 Mb). An X gene was considered to have a conserved counterpart on the Y chromosome if it showed ≥ 30% amino acid identity and an e-value ≤ 10^-5^ and the protein had ≥ 30% query coverage. Genes not meeting these criteria or with no hits, were classified as X-exclusive.

### Functional annotation with Mercator 4

Functional annotation of the X chromosome proteome was performed with Mercator4 v9.0 (Schwacke et al., 2019) using the longest protein isoform of each gene as input. Mercator4 identifiers were matched to gene IDs from the genome annotation and genes were counted per functional bin at the second level of the MapMan hierarchy.

Enrichment of functional categories in the NRR relative to all annotated X chromosome genes was tested with Fisher’s exact test (categories with at least five genes) with Benjamini-Hochberg correction (adjusted p < 0.05).

### GO annotation by homology with *A. thaliana*

Protein sequences of the X-exclusive NRR genes were searched against the *A. thaliana* proteome (TAIR10.1 RefSeq, GCF_000001735.4) using BLASTp (NCBI BLAST+ v2.16.0) on Galaxy. The best hit per query was retained if identity was ≥ 30%, e-value ≤ 10^-5^ and query coverage ≥ 30%. RefSeq accessions were converted to TAIR locus codes and GO Biological Process annotations were retrieved with org.At.tair.db (v3.19.1) (Carlson, 2024), each *C. sativa* gene was then assigned the annotations of its best *A. thaliana* hit. Candidate genes with putative reproductive functions were identified by selecting GO terms from GO.db v3.19.1 (Carlson, 2024), whose names matched terms related to female gametophyte development and fertilization.

## Data availability

The *C. sativa* transcriptomics datasets used in this study were obtained from previously published studies and are publicly available in NCBI SRA archive under BioProject PRJNA1540498 and PRJNA1126191.

## Acknowledgments

This publication has emanated from research conducted with the financial support of Taighde Éireann – Research Ireland under grant no.: IRCLA/2022/3294

## Supplementary Material

### Supplementary Figures

**Figure S1.**
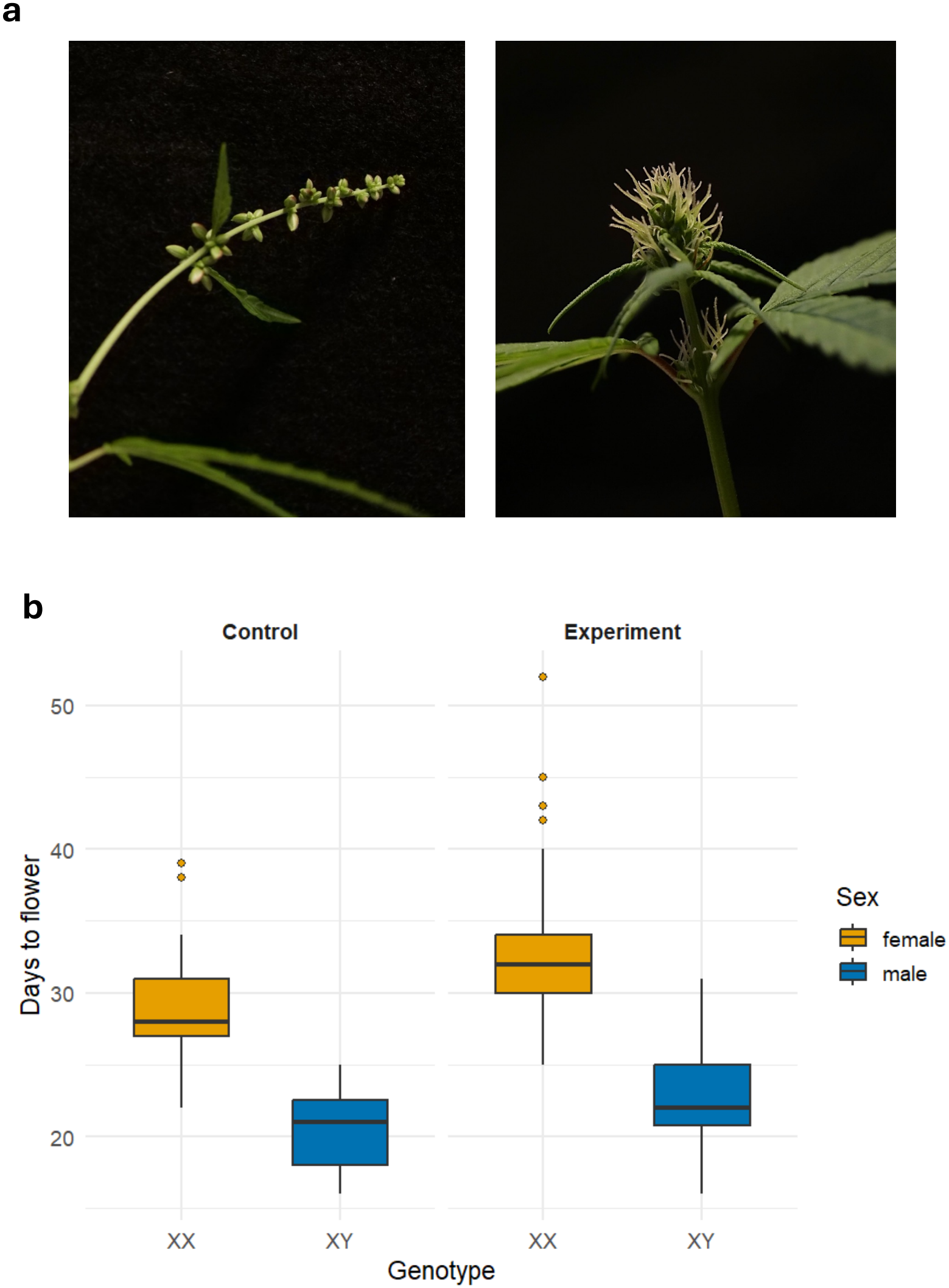
Phenotypic sex determination and flowering time. a) Representative examples of the floral morphology: male plant (left) and female plant (right). b) Days to flower by genotype and experimental group. Box plots show the time to flower for each group according to sex (orange XX, blue XY). Control and experimental groups are shown on the left and right panels, respectively. Boxes represent the median (centre line) and interquartile range (box edges), whiskers extend to 1.5x interquartile and individual points are outliers.

**Figure S2.**
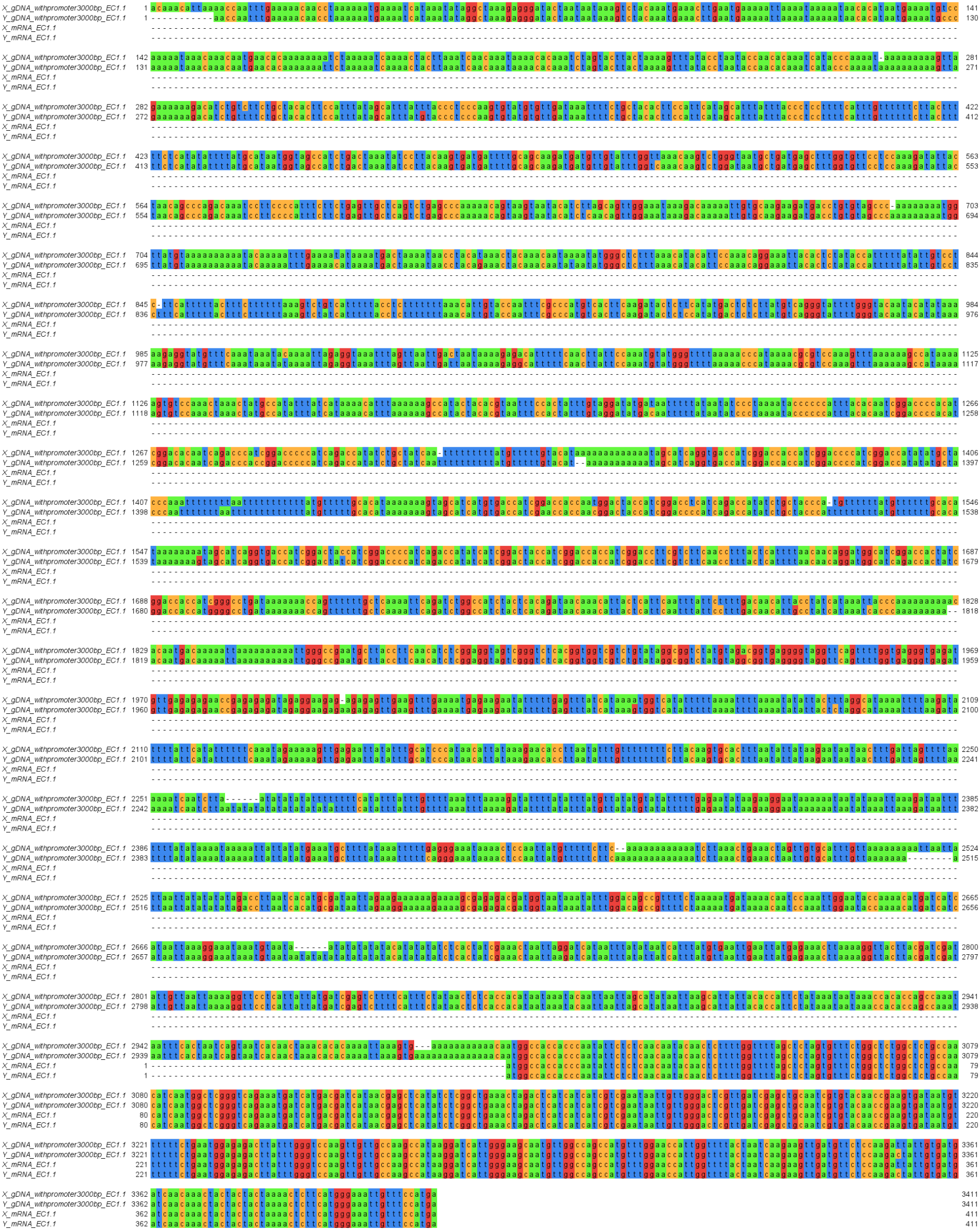
Promoter sequence comparison of EC1.1 between X and Y. Alignment of the X and Y version of *EC1.1,* showing genomic DNA (gDNA) with 3000 bp of upstream sequence and mRNA. Nucleotides are coloured by base. Sequences were aligned with MAFFT v7.526 and visualized in Jalview v2.11.5.2

### Supplementary Tables

**Table S1.** Summary statistics days to flowers based on genotype and group.

| **Group** | **Genotype** | **Mean** | **sd** | **n** |
|---|---|---|---|---|
| Control | XX | 28.8 | 3.61 | 40 |
| Control | XY | 20.3 | 3.08 | 23 |
| Experiment | XX | 32.4 | 4.61 | 89 |
| Experiment | XY | 22.8 | 3.50 | 48 |

## Supplementary note 1

The control population (XX x XY) had a segregation ratio of 63 % female and 37 % male individuals. One explanation for the female bias is that X bearing pollen is more viable than Y bearing pollen, i.e. 63 % of pollen grains carry an X chromosome but only 37 % carry a Y chromosome.

For an XY x XY experimental cross, if the same pollen ratios are assumed and no bias exists for female gametophyte formation this would yield:

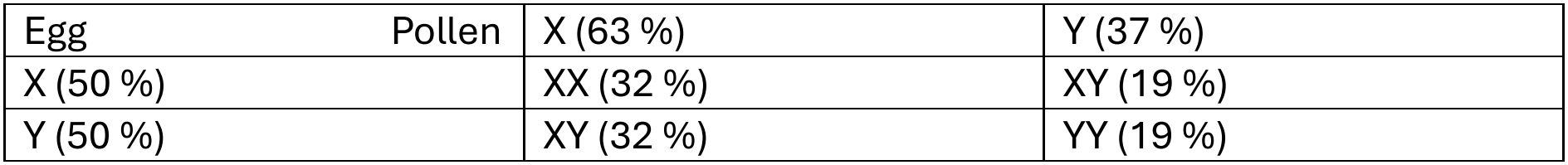

| Egg Pollen | X (63 %) | Y (37 %) |
|---|---|---|
| X (50 %) | XX (32 %) | XY (19 %) |
| Y (50 %) | XY (32 %) | YY (19 %) |

The resulting segregation would be:

32 % XX; 50 % XY; 19 % YY

If YY plants are non-viable the segregation is

39 % XX :61 % XY

This hypothesis was rejected (χ^2^= 37.76, p = 8.02×10^-10^)

If the same bias for female gametophyte as for male gametophyte formation is assumed, then the segregation ratios would be:

| Egg Pollen | X (63 %) | Y (37 %) |
|---|---|---|
| X (63 %) | XX (40 %) | XY (23 %) |
| Y (37 %) | XY (23 %) | YY (14 %) |

The resulting segregation would be:

40 % XX; 46 % XY; 14 % YY

If YY plants are non-viable the segregation is

46 % XX; 54 % XY

This hypothesis was also rejected (χ^2^= 18.22, p = 1.97×10^-5^)

## References

Bachtrog, D. (2013). Y-chromosome evolution: emerging insights into processes of Y-chromosome degeneration. Nat Rev Genet 14, 113–24. doi:10.1038/nrg3366

Boersma, M., Smallbon, T., Donoghue, A.-M., Ansari, O. and Gracie, A. 2018. Industrial hemp production trials in Tasmania. In: Gordon, S. (ed.) Proceedings from the Australian Industrial Hemp Conference. Australia: AgriFutures Australia.

Bouatta, A. M., Anzenberger, F., Riederauer, L., Lepper, A. and Denninger, P. (2025). Polarized subcellular activation of Rho proteins by specific ROPGEFs drives pollen germination in *Arabidopsis thaliana*. PLoS Biol 23, e3003139. doi:10.1371/journal.pbio.3003139

Canadian Food Inspection Agency. 2023. FINOLA [Online]. Goverment of Canada. Available: https://active.inspection.gc.ca/english/plaveg/pbrpov/cropreport/hem/app00002014e.shtml [Accessed 29 September 2026].

Carlson, M. 2024. org.At.tair.db: Genome wide annotation for Arabidopsis. R package version 3.19.1 ed.: Bioconductor.

Chang, F., Gu, Y., Ma, H. and Yang, Z. (2013). AtPRK2 promotes ROP1 activation via RopGEFs in the control of polarized pollen tube growth. Mol Plant 6, 1187–201. doi:10.1093/mp/sss103

Charlesworth, D. (2013). Plant sex chromosome evolution. J Exp Bot 64, 405–20. doi:10.1093/jxb/ers322

Charlesworth, D. (2016). Plant sex chromosomes. Annu. Rev. Plant Biol. 67, 397–420. doi:10.1146/annurev-arplant-043015-111911

Dou, X. Y., Yang, K. Z., Ma, Z. X., Chen, L. Q., Zhang, X. Q., Bai, J. R., et al. (2016). AtTMEM18 plays important roles in pollen tube and vegetative growth in *Arabidopsis*. J Integr Plant Biol 58, 679–92. doi:10.1111/jipb.12459

Drews, G. N. and Koltunow, A. M. (2011). The female gametophyte. Arabidopsis Book 9, e0155. doi:10.1199/tab.0155

Garcia-De Heer, L., Guo, Q., Mieog, J., Nolan, M., Liu, L., Dimopoulos, N., et al. (2025). Transcriptomic analysis of ethephon-induced sex reversion of male *Cannabis sativa* reveals changes in expression of floral homeotic genes and a distinct trichome morphology. J Exp Bot 76, 5401–5418. doi:10.1093/jxb/eraf291

Grini, P. E., Thorstensen, T., Alm, V., Vizcay-Barrena, G., Windju, S. S., Jørstad, T. S., et al. (2009). The ASH1 HOMOLOG 2 (*ASHH2*) Histone H3 Methyltransferase is required for ovule and anther development in *Arabidopsis*. PLOS ONE 4, e7817. doi:10.1371/journal.pone.0007817

Gvozdev, V. A., Kogan, G. L. and Usakin, L. A. (2005). The Y chromosome as a target for acquired and amplified genetic material in evolution. Bioessays 27, 1256–62. doi:10.1002/bies.20321

Hansen, F. T., Madsen, C. K., Nordland, A. M., Grasser, M., Merkle, T. and Grasser, K. D. (2008). A novel family of plant DNA-binding proteins containing both HMG-box and AT-rich interaction domains. Biochemistry 47, 13207–14. doi:10.1021/bi801772k

Harkess, A., Mercati, F., Shan, H.-Y., Sunseri, F., Falavigna, A. and Leebens-Mack, J. (2015). Sex-biased gene expression in dioecious garden asparagus (*Asparagus officinalis*). New Phytol. 207, 883–892. doi:10.1111/nph.13389

Harkess, A., Zhou, J., Xu, C., Bowers, J. E., Van Der Hulst, R., Ayyampalayam, S., et al. (2017). The asparagus genome sheds light on the origin and evolution of a young Y chromosome. Nat. Commun. 8, 1279. doi:10.1038/s41467-017-01064-8

Iqbal, S., Tariq, K., Elatafi, E., Yu, H., Ali, S., Elhendawy, B., et al. (2026). Molecular and environmental regulation of floral development, flowering, and sex differentiation in angiosperms. Discov. Plants 3, 450. doi:10.1007/s44372-026-00925-1

Jamilena, M., Mariotti, B. and Manzano, S. (2008). Plant sex chromosomes: molecular structure and function. Cytogenet. Genome Res. 120, 255–264. doi:10.1159/000121075

Jay, P., Jeffries, D., Hartmann, F. E., Véber, A. and Giraud, T. (2024). Why do sex chromosomes progressively lose recombination? Trends Genet 40, 564–579. doi:10.1016/j.tig.2024.03.005

Klepikova, A. V., Kasianov, A. S., Gerasimov, E. S., Logacheva, M. D. and Penin, A. A. (2016). A high resolution map of the Arabidopsis thaliana developmental transcriptome based on RNA-seq profiling. Plant J 88, 1058–1070. doi:10.1111/tpj.13312

Li, X., Veltsos, P., Cossard, G. G., Gerchen, J. and Pannell, J. R. (2019). YY males of the dioecious plant *Mercurialis annua* are fully viable but produce largely infertile pollen. New Phytol. 224, 1394–1404. doi:10.1111/nph.16016

Li, Y., Tan, X., Wang, M., Li, B., Zhao, Y., Wu, C., et al. (2017). Exocyst subunit SEC3A marks the germination site and is essential for pollen germination in *Arabidopsis thaliana*. Sci. Rep. 7, 40279. doi:10.1038/srep40279

Lynch, R. C., Padgitt-Cobb, L. K., Garfinkel, A. R., Knaus, B. J., Hartwick, N. T., Allsing, N., et al. (2025). Domesticated cannabinoid synthases amid a wild mosaic cannabis pangenome. Nature 643, 1001–1010. doi:10.1038/s41586-025-09065-0

Mathilde, G., Ghislaine, G., Daniel, V. and Georges, P. (2003). The *Arabidopsis MEI1* gene encodes a protein with five BRCT domains that is involved in meiosis-specific DNA repair events independent of SPO11-induced DSBs. Plant J. 35, 465–475. doi:10.1046/j.1365-313X.2003.01820.x

Ming, R., Bendahmane, A. and Renner, S. S. (2011). Sex chromosomes in land plants. Annu. Rev. Plant Biol. 62, 485–514. doi:10.1146/annurev-arplant-042110-103914

Ming, R. and Moore, P. H. (2007). Genomics of sex chromosomes. Curr Opin Plant Biol 10, 123–30. doi:10.1016/j.pbi.2007.01.013

Moliterni, V. M. C., Cattivelli, L., Ranalli, P. and Mandolino, G. (2004). The sexual differentiation of *Cannabis sativa* L.: A morphological and molecular study. Euphytica 140, 95–106. doi:10.1007/s10681-004-4758-7

Pagnussat, G. C., Yu, H.-J., Ngo, Q. A., Rajani, S., Mayalagu, S., Johnson, C. S., et al. (2005). Genetic and molecular identification of genes required for female gametophyte development and function in *Arabidopsis*. Development 132, 603–614. doi:10.1242/dev.01595

Peil, A., Flachowsky, H., Schumann, E. and Weber, W. E. (2003). Sex-linked AFLP markers indicate a pseudoautosomal region in hemp (*Cannabis sativa* L.). Theor. Appl. Genet. 107, 102–109. doi:10.1007/s00122-003-1212-5

Ponnikas, S., Sigeman, H., Abbott, J. K. and Hansson, B. (2018). Why Do Sex Chromosomes Stop Recombining? Trends Genet 34, 492–503. doi:10.1016/j.tig.2018.04.001

Prentout, D., Razumova, O., Rhoné, B., Badouin, H., Henri, H., Feng, C., et al. (2020). An efficient RNA-seq-based segregation analysis identifies the sex chromosomes of *Cannabis sativa*. Genome Res 30, 164–172. doi:10.1101/gr.251207.119

Prentout, D., Stajner, N., Cerenak, A., Tricou, T., Brochier-Armanet, C., Jakse, J., et al. (2021). Plant genera *Cannabis* and *Humulus* share the same pair of well-differentiated sex chromosomes. New Phytol. 231, 1599–1611. doi:10.1111/nph.17456

Reiser, L. and Fischer, R. L. (1993). The Ovule and the Embryo Sac. Plant Cell 5, 1291–1301. doi:10.1105/tpc.5.10.1291

Renner, S. S. (2014). The relative and absolute frequencies of angiosperm sexual systems: dioecy, monoecy, gynodioecy, and an updated online database. Am. J. Bot. 101, 1588–96. doi:10.3732/ajb.1400196

Riera-Begue, A., Toscani, M., Malik, A., Dowling, C. A., Schilling, S. and Melzer, R. (2025). A simple and reliable PCR-based method to differentiate between XX and XY sex genotypes in *Cannabis sativa*. Planta 262, 87. doi:10.1007/s00425-025-04804-z

Sachdev, S., Biswas, R., Roy, A., Nandi, A., Roy, V., Basu, S., et al. (2024). The *Arabidopsis* ARID–HMG DNA-BINDING PROTEIN 15 modulates jasmonic acid signaling by regulating MYC2 during pollen development. Plant Physiol. 196, 996–1013. doi:10.1093/plphys/kiae355

Schwacke, R., Ponce-Soto, G. Y., Krause, K., Bolger, A. M., Arsova, B., Hallab, A., et al. (2019). MapMan4: A refined protein classification and annotation framework applicable to multi-omics data analysis. Mol. Plant 12, 879–892. doi:10.1016/j.molp.2019.01.003

Shi, J., Toscani, M., Dowling, C. A., Schilling, S. and Melzer, R. (2025). Identification of genes associated with sex expression and sex determination in hemp (*Cannabis sativa* L.). Journal of Experimental Botany 76, 175–190. doi:10.1093/jxb/erae429

Stehlik, I. and Barrett, S. C. (2005). Mechanisms governing sex-ratio variation in dioecious *Rumex nivalis*. Evolution 59, 814–25.

Stehlik, I. and Barrett, S. C. (2006). Pollination intensity influences sex ratios in dioecious *Rumex nivalis*, a wind-pollinated plant. Evolution 60, 1207–14. doi:10.1111/j.0014-3820.2006.tb01199.x

Stehlik, I., Kron, P., Barrett, S. C. H. and Husband, B. C. (2007). Sexing pollen reveals female bias in a dioecious plant. New Phytol. 175, 185–194. doi:10.1111/j.1469-8137.2007.02093.x

Steinemann, M. and Steinemann, S. (2000). Common mechanisms of Y chromosome evolution. Genetica 109, 105–11. doi:10.1023/a:1026584016524

Stępiński, D. (2025). Decoding plant ribosomal proteins: multitasking players in cellular games. Cells 14, 473. doi:10.3390/cells14070473

Taylor, D. R. (1994). The genetic basis of sex ratio in *Silene alba* (= *S. latifolia*). Genetics 136, 641–51. doi:10.1093/genetics/136.2.641

Toscani, M., Malik, A., Riera-Begue, A., Dowling, C., Rougemont, Q., Rodríguez De La Vega, R., et al. (2026a). Three closely linked X-chromosomal genes potentially control sex determination in *Cannabis sativa*. New Phytol. 251, 505–522. doi:10.1111/nph.71185

Toscani, M., Riera-Begue, A., Trubanová, N., Schilling, S. and Melzer, R. (2026b). Rapid bursts and long-term stasis: phylogeny, evolutionary dynamics, and expression of B3 transcription factors in *Arabidopsis*, *Cannabis*, and *Humulus*. Front. Plant Sci. Volume 17–2026. doi:10.3389/fpls.2026.1882604

Veltsos, P. and Delph, L. F. (2019). The X chromosome is necessary for ovule production in *Silene latifolia*. PLOS One 14, e0217558. doi:10.1371/journal.pone.0217558

Xia, C., Wang, Y. J., Liang, Y., Niu, Q. K., Tan, X. Y., Chu, L. C., et al. (2014). The ARID-HMG DNA-binding protein AtHMGB15 is required for pollen tube growth in *Arabidopsis thaliana*. Plant J. 79, 741–56. doi:10.1111/tpj.12582

Yan, H., Chen, D., Wang, Y., Sun, Y., Zhao, J., Sun, M., et al. (2016). Ribosomal protein L18aB is required for both male gametophyte function and embryo development in *Arabidopsis*. Sci. Rep. 6, 31195. doi:10.1038/srep31195

Yankova-Tsvetkova, E., Semerdjieva, I., Sikora, V. and Zheljazkov, V. D. (2025). Development of male and female gametophytes in *Cannabis sativa* L. cv. Helena (Cannabaceae). Agronomy 15, 474. doi:10.3390/agronomy15020474

Zhang, Y., Immink, R., Liu, C.-M., Emons, A. M. and Ketelaar, T. (2013). The *Arabidopsis* exocyst subunit SEC3A is essential for embryo development and accumulates in transient puncta at the plasma membrane. New Phytol. 199, 74–88. doi:10.1111/nph.12236

Zhang, Y. and Mccormick, S. (2007). A distinct mechanism regulating a pollen-specific guanine nucleotide exchange factor for the small GTPase Rop in *Arabidopsis thaliana*. Proc. Natl. Acad. Sci. U.S.A. 104, 18830–18835. doi:10.1073/pnas.0705874104

